# Quantifying tissue microstructure in axon-dense and dendrite-dense regions of the hippocampus with multishell diffusion-MRI

**DOI:** 10.64898/2026.12.05.771636

**Authors:** Jonah Kember, Xiaoqian J. Chai

## Abstract

Diffusion-MRI is widely used to non-invasively quantify the microstructure of hippocampal tissue, although it is limited in its specificity. This includes an inability to separately quantify properties of axonal and dendritic neurites (e.g., volume fractions, morphometries). Increasing this specificity has important implications for the non-invasive monitoring of the hippocampus in health and disease. In the hippocampus, axons and dendrites exhibit distinct signatures of molecular diffusion, including differences in diffusivity relative to the curvature of the hippocampal surface and in the magnitude of diffusion kurtosis. Here, using multishell diffusion-MRI collected at clinically feasible acquisition parameters (*b* = 0, 1500, 3000 s/mm^2^; 185 directions; 1.5mm; 22m 40s protocol, *N*=10 Human Connectome Project), we demonstrate that these diffusion signatures discriminate between high-depth and low-depth voxels in the hippocampus, as expected based on the spatial segregation of axons and dendrites across the hippocampal laminae (AUC: mean kurtosis = 0.80 ± 0.02; surface-relative diffusivity = 0.69 ± 0.04; their common spatial gradient = 0.79 ± 0.02; spatial permutation *p*-values < 0.05). Using these signatures, we develop a computational technique that can be applied to multishell diffusion-MRI data to identify axon-dense and dendrite-dense hippocampal voxels. Using this technique, we demonstrate that estimates of neurite microstructure in axon-dense and dendrite-dense regions show medium effect-size differences relative to the whole hippocampus (Cohen’s *d* ranging from 0.39 to 0.64). We also validate this technique in a pediatric sample (aged 5–6 years, *N*=4), and demonstrate it is not explained by partial volume effects, despite being sensitive to the tissue type of neighbouring extra-hippocampal voxels. These results increase the biological specificity of diffusion-MRI, helping to advance it as a tool for non-invasive histology.

## Introduction

Diffusion-MRI is widely used to non-invasively quantify tissue microstructure, including the volume fraction of neurites (e.g., axons, dendrites, glial processes; Weiskopf et al., 2021; Zhang et al., 2012). In the hippocampus, diffusion-MRI has been used to study mechanisms of development, aging, and disease in both clinical and preclinical settings (Jubeir & Jacob, 2026; Karat et al., 2026; Kember et al., 2025; Shahid et al., 2022; van Uden et al., 2016; Weston et al., 2015; Zhao et al., 2023). Current techniques for quantifying hippocampal microstructure with diffusion-MRI, however, lack specificity. This includes an inability to discriminate between axonal and dendritic neurite densities within hippocampal gray-matter. Increasing the specificity of diffusion-MRI metrics to these cellular structures has important implications for our ability to non-invasively monitor hippocampal development and degeneration (DiPiero et al., 2023; van Uden et al., 2016). Indeed, prior rodent work indicates hippocampal axons and dendrites can exhibit opposing responses to the same exposure, such as increased axonal sprouting in CA3 and reduced dendritic branching in CA1 after early-life stress (Brunson et al., 2005).

In the hippocampus, axons and dendrites are spatially segregated across laminar depth. Axons are predominantly located in superficial layers (e.g., alvear pathway, Schaffer collaterals, stratum oriens), while dendrites are primarily located in deeper layers (e.g., stratum radiatum). This spatial information can be used to bias neurite measures towards axons and/or dendrites in the post-processing of diffusion-MRI images, through depth-specific anatomical masking. Indeed, this technique has been applied in diffusion-MRI in rodents, and *ex-vivo* in humans (Beaujoin et al., 2018; Crombe et al., 2018; Göbel-Guéniot et al., 2020; Zhao et al., 2023). The validity of this approach, however, relies on the ability of diffusion-MRI to detect depth-varying signatures of molecular diffusion specific to axons versus dendrites within the hippocampus. It is currently unclear whether such signatures can be non-invasively detected with multishell diffusion-MRI at clinically feasible acquisition parameters (i.e., the 20 minute multi-shell protocol of the Human Connectome Project; Harms et al., 2018). Data acquired at these parameters are complicated by low spatial resolution (supra-millimeter), at which scale hippocampal tissue reflects a heterogeneous mixture of both white-matter and gray-matter.

Prior work investigating the microstructure of the human hippocampus *ex vivo* has identified multiple signatures of molecular diffusion that reliably discriminate axon-dense from dendrite-dense regions (Beaujoin et al., 2018; Shepherd et al., 2007). First, axons are primarily oriented tangential to the curvature of the hippocampus (e.g., Schaffer collaterals, alvear and perforant pathways), whereas dendrites are primarily oriented normal to the curvature of the hippocampus (e.g., apical dendrites). Since neurites restrict diffusion perpendicular to their primary orientation, axon-dense regions exhibit reduced diffusivity in the direction normal to the hippocampal surface, while dendrite-dense regions exhibit reduced diffusivity in the direction tangential to the hippocampal surface (Karat et al., 2024; Khan et al., 2015). Second, in the hippocampus, axons are myelinated while dendrites are unmyelinated, making myelin a highly specific signature of axon-dense regions (Beaujoin et al., 2018; Shepherd et al., 2007). Since gray-matter myelin content is strongly correlated with the magnitude of diffusion kurtosis, axon-dense regions exhibit increased kurtosis relative to dendrite-dense regions (Reveley et al., 2024).

Here, we first assess whether diffusion-MRI is sensitive to the signatures of molecular diffusion known to discriminate axons from dendrites in the hippocampus at clinically feasible acquisition parameters. To do so, we quantify these *a priori* signatures across the hippocampus, then test whether they differ between voxels at low laminar depth (i.e., axon-dense voxels, putatively) and high laminar depth (i.e., dendrite-dense), which we identify from the high-resolution T1-weighted images (0.8 mm). Next, we demonstrate that this technique can be used to define axon-dense and dendrite-dense voxels, allowing for measures of tissue microstructure (i.e., the volume fraction and morphometry of neurite) to be biased towards axons and dendrites. Primary analyses were performed in a subset of healthy young-adult subjects (aged 21 years) who underwent the diffusion-MRI protocol of the Human Connectome Project (*N* = 10; Somerville et al., 2018). We also tested the generalizability of this technique in pediatric subjects from the Human Connectome Project Developmental sample, aged 5 to 6 years old (*N* = 4).

## Results

### Quantifying axonal and dendritic signatures of diffusion in the hippocampus

First, a volumetric segmentation and surface reconstruction of the hippocampus were obtained from the T1-weighted image via HippUnfold (DeKraker et al., 2022). Each surface reconstruction consisted of 7,262 spatially distributed vertices, each of which had an orientation lying orthogonal to the curvature of the hippocampus. We refer to this direction as surface-normal, and its perpendicular directions as surface-tangential. Next, diffusion tensors and kurtosis tensors were fitted to each voxel using the multishell diffusion-MRI data (185 directions at *b* = 1500 s/mm^2^, 3000 s/mm^2^, upsampled from 1.5 to 0.5mm resolution). From these tensors, we calculated the mean kurtosis and the apparent diffusivities (μm^2^/ms) normal and tangential to the hippocampal surface. Surface-relative diffusivities were calculated for each voxel in the hippocampus. To determine the orientation of a voxel’s tensor relative to the curvature of the hippocampus, we used the orientation of the nearest surface-vertex (see McNab et al., 2013, for a cortical application). The log-ratio of these surface-tangential and surface-normal diffusivities were then taken, providing voxel-wise measures of tangential-versus-normal diffusivity; where a value of zero indicates equal diffusion tangential and normal to the hippocampal surface, and positive values indicate increased surface-tangential relative to surface-normal diffusion (as expected in axon-dense regions). A schematic illustrating surface-relative diffusion is provided in Fig 1A, and the code required to conduct this analysis is available at [https://github.com/JonahKember/hippocampus_dMRI].

**Fig 1.**
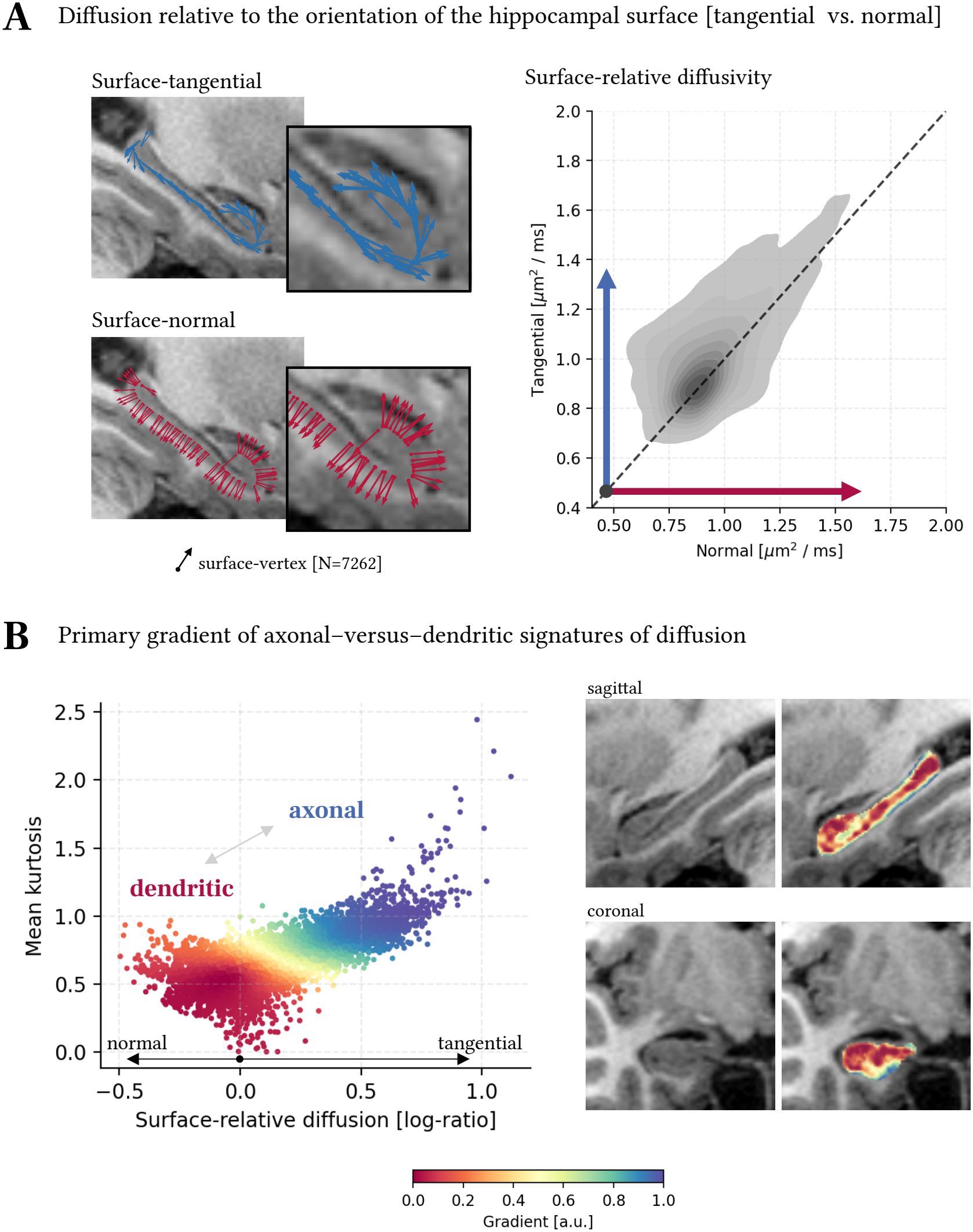
Quantifying axonal and dendritic signatures of diffusion in the hippocampus. (A) Left: sagittal slices of a T1-weighted image of the hippocampus, with overlaid arrows indicating the normal and tangential orientation of the hippocampal surface vertices. Right: kernel density plot of the distribution of diffusivities in the surface-tangential and surface-normal directions. (B) Left: Scatterplot of diffusivity relative to the hippocampal surface [log(tangential / normal)] versus mean kurtosis for all voxels within the hippocampus of sub-HCD0372542. Voxels are coloured according to the primary microstructural gradient [common spatial patterning of surface-relative diffusivity and mean kurtosis]. Right: Sagittal and coronal slices of the hippocampus with an overlay of voxels in the hippocampus coloured according to the gradient. Both plots use the same scale, shown in the colorbar.

Across subjects (*N* = 10), the mean diffusivity within the hippocampus, independent of direction, was 0.90 ± 0.02 *μ*m^2^/ms [range: 0.87, 0.93]. Mean kurtosis was 0.66 ± 0.02 [range: 0.62, 0.69]. These values are consistent with gray matter in healthy adults (Karat et al., 2023), with slightly lower mean kurtosis than previously reported (Zhang et al., 2023). Diffusion in the surface-tangential direction (0.92 ± 0.02 *μ*m^2^/ms [range: 0.90, 0.95]) was greater than in the surface-normal direction (0.85 ± 0.03 *μ*m^2^/ms [range: 0.82, 0.91]). Accordingly, the log-ratio of tangential-to-normal diffusivity was positive in all subjects (0.09 ± 0.02 [range: 0.04, 0.12]), indicating a relatively greater restriction of diffusion normal to the hippocampal surface. Results are reported as the average across left and right hemispheres.

We found that mean kurtosis and the log-ratio of surface-relative diffusion, which were our two signatures of axonal-vs-dendritic diffusion, were positively correlated across voxels: *r* = 0.56 ± 0.08 [range: 0.42, 0.69], as can be seen in Fig 1B. This indicated that voxels with increased tangential-versus-normal diffusion also tended to exhibit higher kurtosis, in line with the expected signature of axon-dense versus dendrite-dense regions. To capture this common trend, we modeled the principal pattern of spatial variation in these metrics using a gradient-mapping technique (Bernhardt et al., 2022). Specifically, we fitted a Spectral Embedding model on the voxel-wise [mean-kurtosis, log-ratio] matrix, then took the first component. This allowed us to summarize our axonal-versus-dendritic signatures according to a single spatial component, thereby capturing the primary gradient of neurite microstructure. This gradient is shown in the scatterplot of Fig 1B, where voxels are colored according to gradient scores and overlaid on both a sagittal and coronal slice of a T1-weighted image.

### Diffusion signatures differ between low-depth and high-depth hippocampal voxels

Next, we tested whether our three signatures of axonal-versus-dendritic diffusion (surface-relative diffusion, kurtosis, neurite gradient) differed between low-depth and high-depth voxels of the hippocampus. To do so, we first split voxels into low-depth and high-depth based on spatial proximity to the outer hippocampal boundary (median split), determined from the sub-millimeter resolution T1-weighted image surface-reconstruction (see Fig 2A). Then, we examined the discriminability (ROC-AUC) of our metrics between these low-depth and high-depth voxels. Significance was assessed through spatial permutation testing, where 500 null models were created which permuted voxel location while maintaining spatial autocorrelation (Burt et al., 2020).

**Fig 2.**
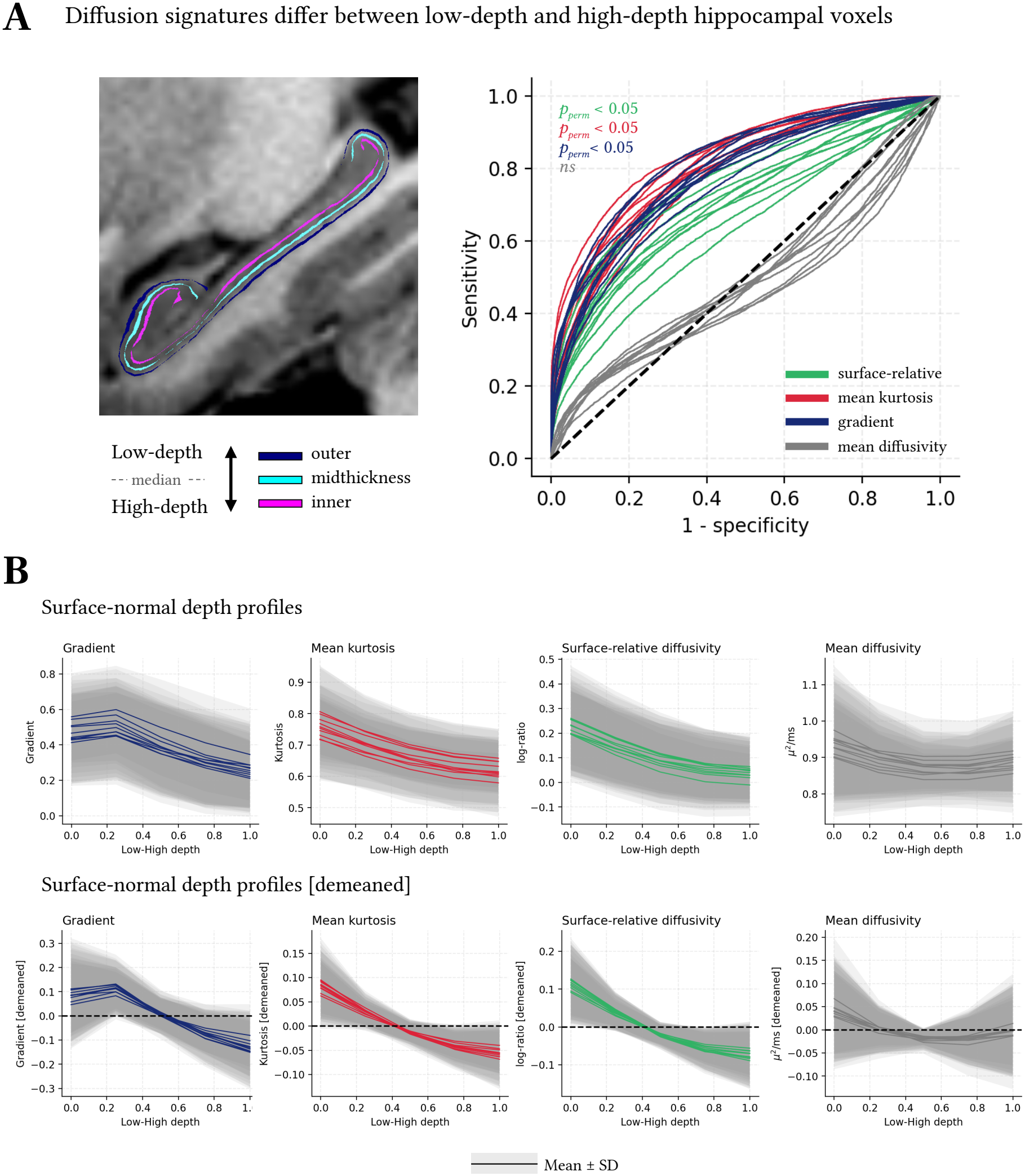
Diffusion signatures differ between low-depth and high-depth hippocampal voxels. (A) Left: sagittal slice of a T1-weighted image focused on the hippocampus. The inner, outer, and midthickness surface-reconstructions from HippUnfold are overlaid. Right: Receiver Operating Characteristic (ROC) curves indicating the discriminability (sensitivity and specificity) of diffusion-metrics to hippocampal depth, with the median depth as a cutoff. (B) Line plots showing, for each subject, the average metric (e.g., mean kurtosis) sampled at various laminar depths across all hippocampal vertices (low-depth: towards the outer hippocampal surface; high-depth: towards the inner hippocampal surface). Shaded error bars reflect the standard deviation across vertices. The bottom row of line plots show demeaned metrics, to remove between-subject variation.

Across all subjects, we found that our metrics of axonal-vs-dendritic diffusion discriminated significantly between low-depth and high-depth voxels (see Fig 2A, right). Across metrics, AUC values were moderate (AUC: 0.69 to 0.80). Specifically, mean kurtosis had an AUC of 0.80 ± 0.02 [range: 0.77, 0.84], surface-relative diffusion (log-ratio) had an AUC of 0.69 ± 0.04 [range: 0.63, 0.78], and the microstructural gradient had an AUC of 0.79 ± 0.02 [range: 0.76, 0.84]. For each metric, spatial permutation testing revealed these were well outside the null distributions (all permutation *p*-values < 0.05). To appreciate how the specific values of each metric differed continuously with laminar depth, we sampled each metric along the surface normal of hippocampal vertices, from the outer to inner boundary (presented in Fig 2B).

Interestingly, however, mean diffusivity independent of direction did not discriminate between low-depth and high-depth voxels, with an AUC of 0.51 ± 0.03 [range: 0.46, 0.55], as shown in Fig 2. Spatial permutation testing indicated mean diffusivity discriminability was not significant in any subjects, although two subjects showed a trend towards significance (AUC: min-*p* = .09). This indicates that low-depth and high-depth voxels primarily differ according to the magnitude of kurtosis and the direction of diffusion relative to the surface, rather than the magnitude of diffusion.

We also tested whether these results could be explained by partial voluming from neighbouring extra-hippocampal voxels. To do so, we first segmented voxels in the T1-weighted image into cerebrospinal-fluid (CSF), gray-matter, and white-mater tissue-types. We then subdivided voxels in the hippocampus based on the tissue-type of the nearest extra-hippocampal voxel (e.g., CSF adjacent, gray-matter adjacent, white-matter adjacent), and assessed discriminability of low-depth and high-depth voxels within each of these voxel subsets. We reasoned that if effects are consistent regardless of the neighbouring tissue type, this would be strong evidence the effects are not solely driven by partial voluming from extra-hippocampal voxels. We found that, in gray-matter adjacent voxels, the neurite gradient showed a significant difference between low-depth and high-depth voxels (AUC: 0.77 ± .023 [range: 0.74, 0.82], *p-*values < .002). This was also the case for white-matter adjacent voxels (AUC: 0.88 ± 0.04 [range: .81, .93], *p-*values < .002). For CSF, findings were inconsistent (AUC: 0.63 ± 0.04 [range: 0.58, 0.68]), with only 4/10 subjects showing a significant difference in both hemispheres, and 2/10 subjects showing a marginally significant difference (*p* < .10). These findings were similar for surface-relative diffusion and mean kurtosis, with high discriminability between low-depth and high-depth voxels for gray-matter adjacent voxels and white-matter adjacent voxels, and less consistent differences for CSF adjacent voxels. Overall, these results indicate that axonal versus dendritic signatures of diffusion can not be fully explained by partial voluming from any one tissue type. However, they are sensitive to partial voluming.

### Axonal versus dendritic signatures can be used to increase the specificity of dMRI metrics

The above analyses confirmed that dMRI collected at clinically feasible acquisition parameters is sensitive to the axonal-versus-dendritic signatures of diffusion that are known to differ with depth across the hippocampus. These findings indicate that, in theory, dMRI metrics may be differentially biased towards axon-dense or dendrite-dense regions, thereby increasing the specificity of dMRI to cellular neurite structures. As proof-of-concept, we demonstrate such a technique below, where voxel-wise signatures of axonal versus dendritic diffusion are used to separately estimate diffusion-MRI metrics in axon-dense and dendrite-dense voxels. This is similar, in theory, to *ex vivo* dMRI work (Beaujoin et al., 2018).

First, we clustered hippocampal voxels into those that exhibited either an axonal or dendritic signature by fitting a 2-component Gaussian mixture model on the microstructural gradient scores. Visual inspection of these tissue decompositions overlaid on the high-resolution T1-weighted images suggests axon-dense regions partially, although not fully, overlapped with voxels showing increased T1-intensity (i.e., the myelin-dense alvear pathway), as can be seen in Fig 3A. Across subjects, we found that 56.24 ± 2.78% [range: 52.02%, 60.38%] of hippocampal volume was classified as exhibiting a dendritic signature, while 43.76 ± 2.78% [range: 39.62%, 47.98%] was classified as exhibiting an axonal signature. This data-driven clustering showed high spatial overlap with the laminar depth masks (low-depth vs high-depth), with the average Dice coefficient equal to 0.69 ± .03 [range: 0.65, 0.75].

**Fig 3.**
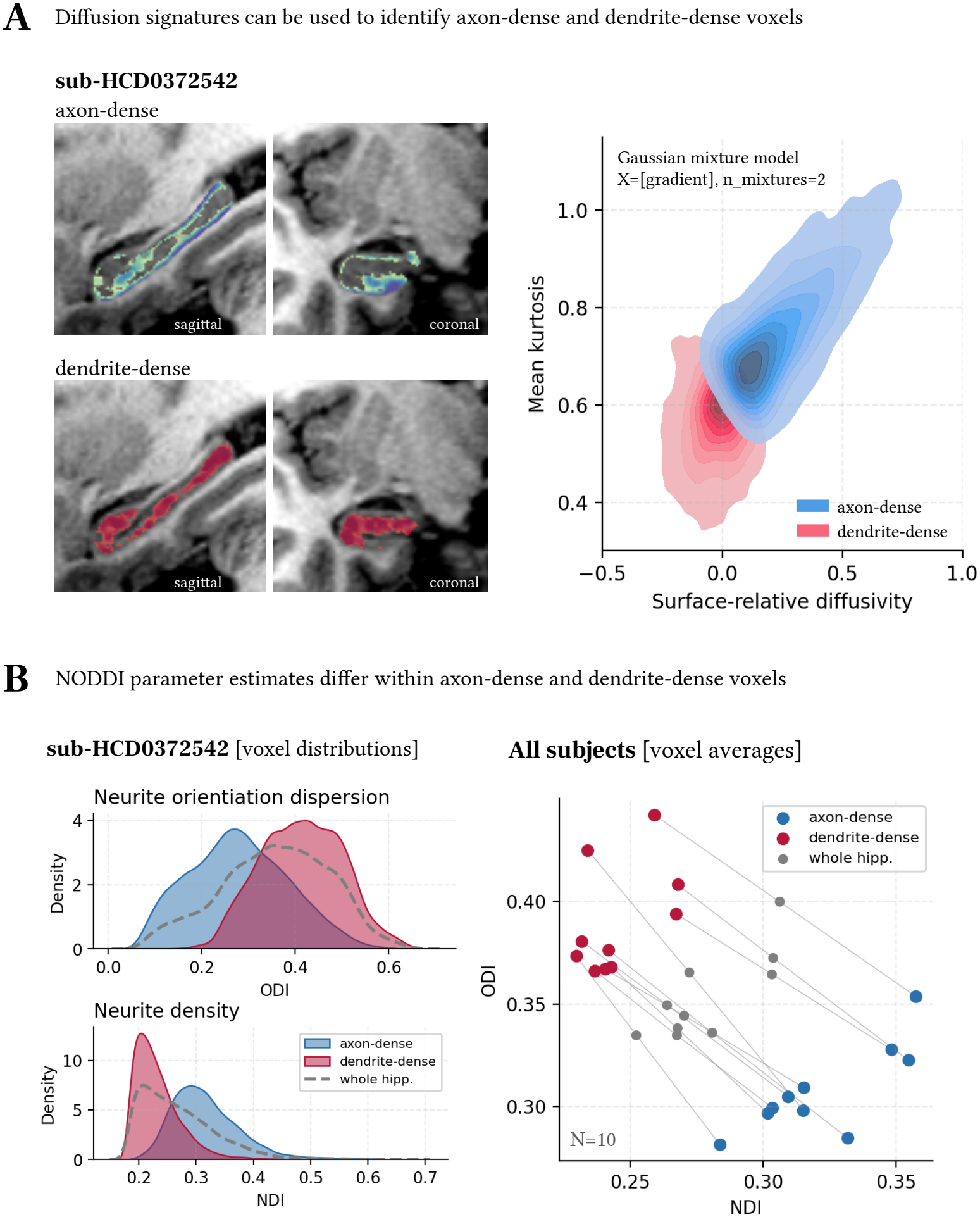
Axonal versus dendritic signatures can be used to increase the specificity of dMRI metrics. (A) Left: Sagittal and coronal slices of a T1-weighted image focused on the hippocampus. Blue-colored voxels (top row) are identified from the Gaussian Mixture model as belonging to the axon-dense distribution; red-colored voxels (bottom row) identified as dendrite-dense. Right: 2D kernel density plot showing the distribution of axonal-versus-dendritic diffusion signatures (*x*=log-ratio of surface-relative diffusivity, *y=*mean kurtosis) for voxels identified as axon-dense and dendrite-dense. (B) Left: Kernel density plots showing the distribution of NODDI parameters for axon-dense and dendrite-dense voxels, with an outline of the whole-hippocampus distributions shown as a dashed gray line. Right: lineplots showing the average NDI and ODI for all subjects, for axon-dense voxels (blue), dendrite-dense voxels (red) and whole-hippocampus (gray). NODDI: Neurite Orientation Dispersion and Density Imaging.

**Fig 4.**
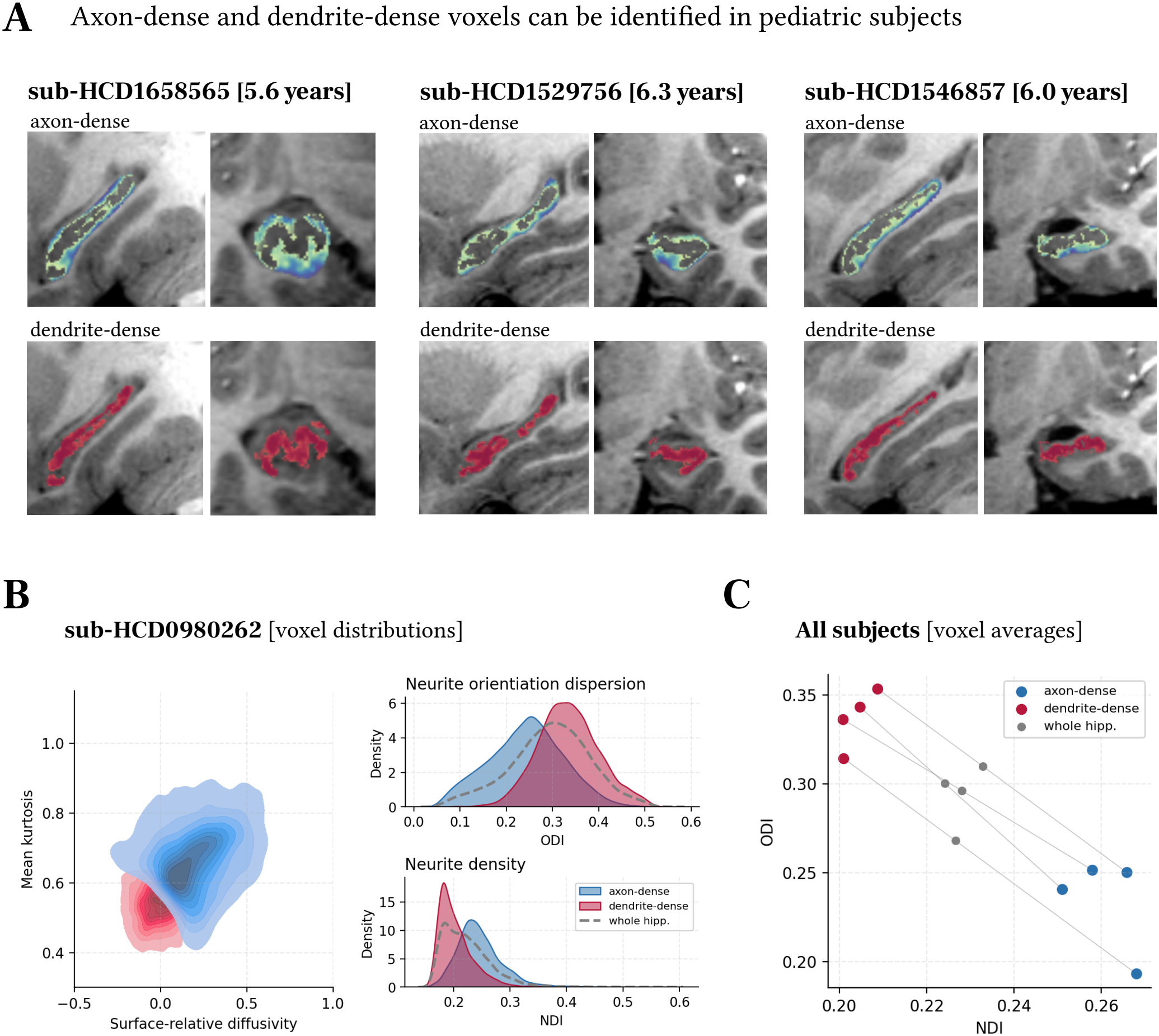
Findings generalize to pediatric subjects. (A) Sagittal and coronal slices of T1-weighted images showing axon-dense (top-row, blue) and dendrite-dense (bottom-row, red) voxels in the hippocampus of three pediatric subjects. (B) Kernel density plots showing the distributions of NODDI parameters (NDI, ODI) for axon-dense, dendrite-dense, and whole-hippocampus voxels for a specific pediatric subject. (C) Line-plots showing how the average NDI and ODI differ according to voxel sets (i.e., axon-dense, dendrite-dense, whole-hippocampus) within pediatric subjects.

Next, we fitted the Neurite Orientation Dispersion and Density Imaging (NODDI) model, and separately quantified the volume fraction/density (NDI) and orientation dispersion (ODI) of neurite within axon-dense and dendrite-dense regions.

Finally, to confirm the utility of this technique, we assessed the extent to which these estimates within axon-dense and dendrite-dense regions differed from whole-hippocampus estimates. Across subjects, we found that axon-dense regions had an average NDI of 0.32 ± 0.02 [range: 0.28, 0.36], and an average ODI of 0.31 ± 0.02 [range: 0.28, 0.35]. NDI estimates had a medium effect-size difference compared to whole-hippocampus estimates (Cohen’s *d*: 0.64 ± 0.05), while ODI estimates showed a medium effect-size difference compared to whole-hippocampus estimates (Cohen’s *d*: –0.45 ± 0.08). Dendrite-dense regions had an average NDI of 0.25 ± 0.01 [range: 0.23, 0.27], and an average ODI of 0.39 ± 0.03 [range: 0.36, 0.44]. NDI estimates had a medium effect-size difference compared to whole-hippocampus estimates (Cohen’s *d*: –0.56 ± 0.05), while ODI estimates showed a medium effect-size difference compared to whole-hippocampus estimates (Cohen’s *d*: 0.39 ± 0.08). Differences in NODDI parameter estimates at the single-subject level (i.e., parameter distributions for axon-dense, dendrite-dense, and whole hippocampus voxels) are shown in Fig 3B; with results for all subjects shown in Fig 3B. Overall, these results indicate that techniques which capitalize on the signatures of diffusion known to discriminate axon-dense from dendrite-dense regions yield measures of hippocampal microstructure that are meaningfully distinct from whole hippocampal averages.

### Findings generalize to pediatric subjects

Finally, to facilitate the use of this technique in pediatric samples, we examined whether the above findings generalized to a set of subjects aged 5 – 6 years old (*N*=4). In general, while the hippocampus was volumetrically smaller (–232 mm^3^ relative to adults: Pediatric: 2614 mm^3^; Adult: 2846 mm^3^; Cohen’s *d* = 1.00) we found that diffusion-MRI exhibited similar, although slightly reduced, sensitivity to axonal-vs-dendritic signatures. This was true within the smallest hippocampus (HCD1529756, left hemisphere: 2318 mm^3^), which was at 81.4% the volume of an adult hippocampus.

Specifically, in the pediatric subjects, each signature discriminated significantly between low-depth and high-depth voxels, including: the log-ratio of surface relative diffusion: AUC = 0.68 ± 0.06 [range: 0.60, 0.73], mean kurtosis: AUC = 0.75 ± 0.08 [range: 0.63, 0.82], and the spatial-gradient: AUC = 0.75 ± 0.08 [range: 0.64, 0.80]. AUC values were outside the null distribution in all subjects (permutation *p*-values < 0.05).

We also tested whether this discrimination was influenced by partial voluming, by examining whether signatures discriminated significantly between low-depth and high-depth voxels regardless of neighbouring tissue-type (CSF, gray-matter, white-matter). Results were promising, although mixed. The spatial gradient showed significant discriminative ability for all neighbouring tissue types in 3/4 subjects (max-*p* of left/right hemispheres < .05); mean kurtosis was significant in 3/4 subjects; the log-ratio of surface-relative diffusion in 2/4 subjects (3/4 with marginal significance; max-*p* of left/right hemispheres < .10). We also found that mean diffusivity discriminated significantly (*p* < 0.05) between low-depth and high-depth voxels in 1/4 subjects (sub-HCD1546857; as can be seen in Fig A), further indicating potential partial voluming effects.

We also found that our data-driven clustering of the hippocampus into axon-dense and dendrite-dense regions showed moderate spatial overlap with the low-depth and high-depth voxels (Dice: 0.66 ± 0.04 [range: 0.59, 0.69]). When estimating NDI and ODI within axon-dense and dendrite-dense voxels, we found that they exhibited medium effect-size differences compared to whole-hippocampal averages. Specifically, dendrite-voxels had an NDI of 0.20 ± 0.01 (Cohen’s *d* versus whole-hippocampus: –0.57 ± 0.05), and an ODI of 0.34 ± 0.01 (Cohen’s *d* versus whole-hippocampus: 0.49 ± 0.02). Axon-voxels had an NDI of 0.26 ± 0.01 (Cohen’s *d* versus whole-hippocampus: 0.69 ± 0.12), and an ODI of 0.23 ± 0.02 (Cohen’s *d* versus whole-hippocampus: –0.64 ± 0.11).

## Discussion

Together, these results indicate that multishell diffusion-MRI is sensitive to signatures of molecular diffusion within the hippocampus known to discriminate axon-dense from dendrite-dense regions (Beaujoin et al., 2018; Karat et al., 2023). This includes: a relative increase in diffusivity oriented normal versus tangential to the curvature of the hippocampal surface, as well as decreased diffusion kurtosis, in high-depth dendrite-dense regions. After demonstrating these signatures exhibit moderate discriminability across laminar depth (AUC ≅ 0.70 to 0.80), we introduce a technique that can be used to explicitly decompose the hippocampus into axon-dense and dendrite-dense voxels. This allows for quantitative measures of tissue microstructure in the hippocampus to be separately estimated for axon-dense and dendrite-dense regions. We apply this technique on multi-shell diffusion-MRI data acquired from approximately 20 minutes of 3T scan-time, making it feasible in clinical settings. It can also be applied in pediatric subjects, where we found promising results in subjects whose hippocampal volumes are only 81.4% that of the adult hippocampus. To facilitate the use of this technique, we have made the Python code openly available (see Code Availability).

We foresee this technique being useful in multiple contexts where the non-invasive quantification of hippocampal microstructure is required. First, during development, where axons and dendrites in the hippocampus exhibit a protracted period of susceptibility to biological adversity (e.g., cerebral oxygenation disruptions, stress-related signaling), this technique may be useful in linking disrupted circuit development in the hippocampus with specific sources of biological and environmental adversity (Malave et al., 2022; White et al., 2024). Second, during neurodegeneration, including Alzheimer’s disease, this technique may be useful in identifying sensitive measures of neuropathology linked to cognitive decline (Tzioras et al., 2023).

More broadly, these results indicate that the magnitude of diffusion relative to the orientation of known anatomical structures can be used to increase the biological specificity of diffusion-MRI. This approach may be useful elsewhere in the cortex, by examining the magnitude of diffusion in relation to the orientation of the cortical surface (FreeSurfer reconstructions). While diffusion anisotropy is broadly used to interrogate white-matter microstructure, it is less often used within gray-matter, due in part to the relatively isotropic diffusion that occurs within the heterogeneous microstructural environment. However, our results indicate this information may still be useful, when integrated with anatomical priors. With this in mind, future work may assess whether simple metrics, including the magnitude of surface-tangential and surface-normal diffusivity, are differentially sensitive to axonal and dendritic densities in the cortex.

## Limitations

For analysis, we used the median laminar depth to define axon-dense and dendrite-dense regions. While this heuristic is based on the principle of hippocampal organization, where axonal and dendritic density vary with laminar depth, it does not fully capture the microstructural heterogeneity of the hippocampus (e.g., the overlap of perforant pathway axons with apical dendrites within the high-depth stratum radiatum).

## Methods

### Sample

Subjects were taken from the Human Connectome Project (HCP)-Development Cohort. We opted to use the adult subjects in the Development Cohort, rather than the standard HCP cohort, since the diffusion-MRI protocol is considerably shorter (22m 40s versus 55min), and is therefore more clinically feasible. For primary analyses, we used the oldest 10 subjects in the cohort (all aged 21 years old; 5 male, 5 female); for pediatric generalizability analyses, we used the youngest 4 subjects in the cohort (range: 5.67 to 6.42 years old; 2 male, 2 female). Anonymized HCP-D subject IDs used in the study were, for adult subjects: HCD0372542, HCD0812746, HCD1016929, HCD1237844, HCD1395458, HCD1656359, HCD1854767, HCD1961263, HCD2499576, and HCD2841965; and for pediatric subjects: HCD0980262, HCD1529756, HCD1546857, and HCD1658565. Figures in the main text were created using the first subject when sorted alphanumerically (HCD0372542).

### MRI data acquisition and preprocessing

MRI data were acquired on a Siemens 3T Prisma scanner equipped with 80 mT/m gradients (slew rate = 200 T/m/s) and a 32-channel head coil. High-resolution T1-weighted structural images were collected at 0.8 mm isotropic resolution (sagittal field of view = 256 × 240 × 166 mm; acquisition matrix = 320 × 300; 208 slices), incorporating 7.7% slice oversampling, two-fold in-plane acceleration in the phase-encoding direction, and a receiver bandwidth of 744 Hz/pixel. Parameters included TR/TI = 2500/1000 ms, four echo times (TE = 1.8, 3.6, 5.4, 7.2 ms), a flip angle of 8°, and up to 30 signal averages. Water excitation was applied to reduce fat signal from the scalp and bone marrow.

Diffusion-weighted data were obtained at 1.5 mm isotropic resolution using a multiband acceleration factor of 4, TR = 3.23 s, and partial Fourier sampling (6/8), without in-plane acceleration. A total of 185 diffusion directions were sampled across two shells (b = 1500 and 3000 s/mm^2^), with each direction acquired using both anterior–posterior and posterior–anterior phase encoding. Data were collected across four runs and included 28 interspersed b = 0 s/mm^2^ volumes. Preprocessing of diffusion data included denoising using Marchenko–Pastur principal component analysis as implemented in MRtrix3, followed by correction for motion and eddy current distortions using FSL, and adjustment for gradient nonlinearity using FreeSurfer (Fischl, 2012; Jenkinson et al., 2012; Tournier et al., 2019).

### Image processing

To align diffusion-weighted images to T1-weighted images, we first created a mean *b*0 image by: averaging across the 28 *b*=0 s/mm^2^ images, upsampling to 0.5mm resolution, then smoothing the resulting image with the adaptive soft-matching algorithm. We then performed two rigid transforms, one at the whole-brain level, and another that was hemisphere-specific, and applied within a bounding box of the hippocampus. Transformations were generated with Advanced Normalization Tools (ANTs; Tustison et al., 2021). Upsampling was performed with MRtriX3 (Tournier et al., 2019).

The hippocampus was volumetrically segmented from the T1-weighted images (0.8mm resolution) with HippUnfold (DeKraker et al., 2022). Surface reconstructions from HippUnfold (0.5mm spacing) were used to define surface-normal and surface-tangential diffusivity. Diffusion tensors and kurtosis tensors were reconstructed with Dipy software (Garyfallidis et al., 2014). To classify extra-hippocampal voxels into tissue-types (CSF, gray-matter, white-matter), the TissueClassifierHRMI from the Dipy package was used with 3 tissue-types.

Neurite density and orientation dispersion metrics were fitted using the AMICO implementation of NODDI, via the KitWare Medical *kwneuro* python package [https://github.com/KitwareMedical/kwneuro]. To ensure the underlying NODDI model was well-suited for gray-matter, we set the intrinsic parallel diffusivity to 1.10μm^2^/ms (Guerrero et al., 2019). Additional input–output analyses and visualization were performed with Nibabel and Connectome workbench (Brett et al., 2023; Marcus et al., 2013).

### Statistical analysis

Spatial gradients were derived by fitting a SpectralEmbedding model, from the manifold module of scikit-learn (Pedregosa et al., 2011), on voxel-wise signatures of axonal-versus-dendritic diffusion. The input matrix, for each hippocampus (left/right hemispheres fitted separately) was N-voxels long and two features wide (surface-relative diffusion, mean kurtosis). The output spatial gradients were clustered using a Gaussian Mixture model with 2 mixtures. Spatial permutation testing was done through the brainsmash package, which generates randomized volumetric maps with the spatial auto-correlation of the original map maintained (Burt et al., 2020).

Receiver Operating Characteristic (ROC) curves and their areas (AUC) were calculated with scikit-learn. Correlations and Cohen’s *d* effect-sizes were estimated with the python package *Pingouin* (Vallat, 2018). Diffusion-MRI metrics were sampled along the surface-normal (see Fig 2B) between the inner and outer hippocampal boundaries using the Nilearn function vol_to_surf, with depth sampling (Nilearn contributors et al., 2026).

## CReDIT Author Statement

### Jonah Kember

Conceptualization, Methodology, Software, Validation, Formal analysis, Investigation, Resources, Data Curation, Writing - Original Draft, Writing - Review & Editing, Visualization, Funding acquisition

### Xiaoqian Chai

Supervision.

## Data availability

Raw data are openly available, following completion of a data usage agreement, from: [https://www.humanconnectome.org/study/hcp-lifespan-development/data-releases]

## Code availability

Python code that can be used to identify axon-dense and dendrite-dense regions of the hippocampus from multishell diffusion-MRI data has been shared to GitHub: [https://github.com/JonahKember/hippocampus_dMRI].

